# Reduced protein concentration reconciles fluorescent ribosome reporters with bacterial growth laws under translation inhibition

**DOI:** 10.64898/2026.12.04.771394

**Authors:** Maryalbis Patiño Suarez, Ashley L. Nord, Luca Ciandrini

## Abstract

Bacterial growth laws link cell physiology to ribosome allocation, commonly quantified as the mass fraction of the proteome invested in ribosomal proteins. Classically, ribosome allocation is tracked by measurements of the RNA-to-protein ratio or by proteomics. Fluorescent reporters fused to ribosomal proteins could accelerate this quantification, allow high-throughput exploration of new quantitative laws, and reach single-cell resolution. However, recent reports suggest that ribosome-tagged reporters fail to reproduce the increase in ribosomal allocation under sub-lethal chloramphenicol in *E. coli*. Here we measure RNA, protein and reporter fluorescence in the same cultures, and image single cells. We show that translation inhibition by chloramphenicol reduces the protein mass fraction of the biomass, so that ribosome allocation can no longer be assumed proportional to ribosome content per biomass. Fluorescence per biomass follows ribosome content, apart from a modest loss of fluorescence per ribosome with no clear dose dependence, and normalising it by total protein largely recovers allocation. In contrast, fluorescence per cell volume remains nearly constant. We relate this difference between bulk and single-cell measurements to the lower cellular dry-mass density observed during translation inhibition. Bulk and single-cell fluorescence are related through this density, and using published values, bulk measurements predict single-cell ones with no fitted parameter. The apparent failure of ribosome-tagged reporters therefore arises largely from comparing different quantities. Ribosome reporters remain informative, provided that their normalisation and brightness are taken into account.

## I. INTRODUCTION

Since the late 1950s, quantitative microbial physiology has revealed robust relationships between cellular composition and growth rate [1]. These early works showed that, at a given temperature, cell size and macromolecular composition depend on the growth rate rather than the specific chemical composition of the medium. For instance, the richer the nutrients, the faster cells grow and the larger their RNA content relative to protein, with RNA/protein ratio increasing linearly with growth rate. This picture was subsequently developed in terms of proteome allocation [2]: the proteome is coarse-grained into a few functional sectors whose mass fractions sum to one. Cell adjust those fractions to the growth condition, and because the total is fixed, expanding one sector comes at the expenses of others [3]. The ribosomal sector is the most studied: its allocation *ϕ*_*R*_, defined as the fraction of the total protein mass invested in ribosomal proteins (Fig. 1A), is tracked experimentally through the RNA-to-protein mass ratio (Fig. 1B), to which it is proportional (Fig. 1C) [3]. Classic bacterial *growth laws* link the exponential growth rate *λ* to *ϕ*_*R*_. Under nutrient variation, *ϕ*_*R*_ increases linearly with *λ* (nutrient line). Conversely, under translation inhibition by sub-lethal concentrations of antibiotics, *ϕ*_*R*_ increases as *λ* decreases, with a slope set by the nutrient environment (translation-inhibition line), Fig. 1. Both relationships can be understood within coarse-grained resource-allocation models that account for flux balance and on the autocatalytic synthesis of ribosomes [2, 3]. These relationships have motivated predictive models of bacterial resource allocation, growth inhibition, nutrient-dependent antibiotic susceptibility, and drug interactions [2–5].

**FIG 1.**
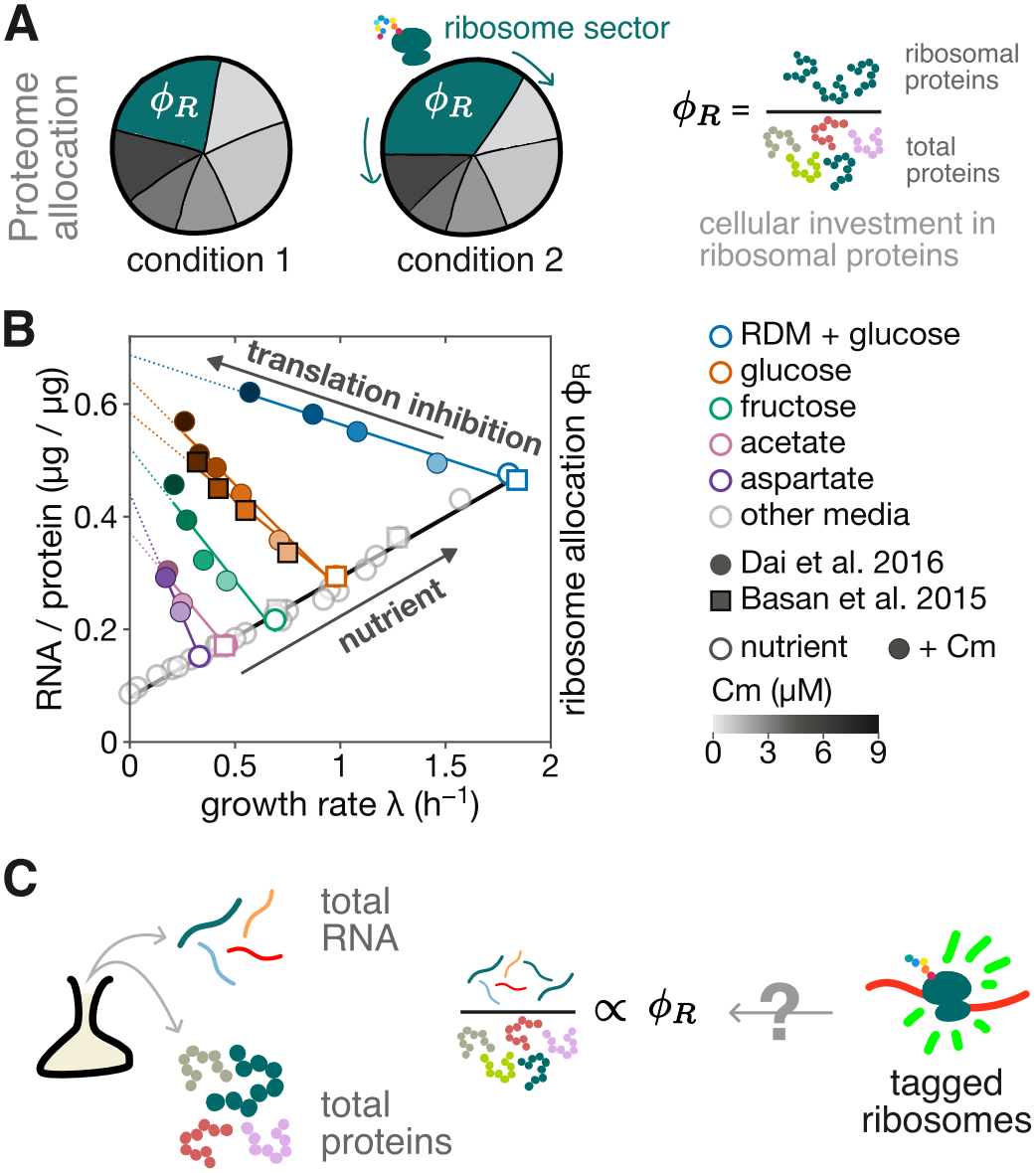
RNA-to-protein ratio is a proxy for ribosome allocation. (**A**) Coarse-grained view of the proteome as a set of sectors whose mass fractions sum to one. The ribosomal sector *ϕ*_*R*_ is the fraction of the total protein mass invested in ribosomal proteins. From one growth condition to another, cells change this allocation, and a sector expands at the expense of the others. (**B**) Growth laws in *E. coli* : RNA-to-protein mass ratio, proportional to *ϕ*_*R*_ (right axis, no scale), against growth rate *λ*. Data from Dai *et al*. [6] (circles) and Basan *et al*. [7] (squares), listed in Table S1. Open symbols: nutrient series without chloramphenicol (Cm). Filled symbols: translation inhibition with Cm, shaded from light to dark with increasing concentration (2 to 9 µM). Colours mark the media in which a Cm series was measured; grey, other media. RDM, rich defined medium. Black line (nutrient line): least-squares linear fit to the nutrient conditions of both studies, stationary phase excluded. Coloured lines (translation-inhibition lines): least-squares linear fit to each Cm series of each study, including its point without Cm; solid over the measured growth rates, dotted when extrapolated to *λ* = 0. Arrows indicate increasing nutrient quality and increasing translation inhibition. (**C**) The RNA-to-protein ratio, obtained from bulk measurements of total RNA and total protein, is proportional to *ϕ*_*R*_. Can fluorescence from tagged ribosomes provide an alternative measure of ribosomal allocation?

Classical measurements of RNA and protein content are performed in bulk and are relatively laborious, limiting the number of conditions that can be explored, see Fig. 1C. Fluorescent reporters offer an attractive alternative that would also make it possible to investigate ribosome allocation at the single-cell level. They have been exploited to investigate how different proteome sectors behave under translation inhibition [8]. More recently, fluorescent fusions to ribosomal proteins [9] have successfully reproduced ribosome allocation across nutrient conditions in batch cultures using fluorescence normalized by optical density as a proxy for *ϕ*_*R*_. In single cell mother machine experiments, population averages across two media were consistent with the batch measurements, whereas within a medium ribosome concentration correlated only weakly with growth rate [9]. However, recent works have challenged the reliability of fluorescent ribosomal reporters under translation inhibition, reporting that their fluorescence fails to reproduce the increase in ribosome allocation under sublethal dosage of chloramphenicol, even for population averages [10, 11]. Here we provide an alternative explanation for this apparent failure to reproduce ribosome allocation under translation inhibition. By combining a reanalysis of published data with new bulk and single-cell measurements, we revisit how fluorescence relates to ribosomal allocation, abundance, and concentration, and show why distinguishing these quantities is essential for interpreting the response to translation inhibition.

## II. RESULTS

### A. Ribosome allocation is distinct from ribosome abundance and concentration

The RNA-to-protein ratio is proportional to the ribosome mass fraction *ϕ*_*R*_ = *M*_*R*_*/M*_*P*_ , where *M*_*R*_ and *M*_*P*_ represent the total mass of ribosomal proteins and of all proteins, respectively. The proportionality constant linking the RNA-to-protein ratio and *ϕ*_*R*_ is determined from the RNA and protein composition of ribosomes (see Materials and Methods). Subsequent quantitative proteomics studies have independently characterized growth-dependent changes in ribosomal protein mass fractions across different conditions in *E. coli* and *S. cerevisiae* [12–14].

Importantly, ribosomal allocation is a relative quantity and must be distinguished from ribosome abundance (number of ribosomes per cell), and ribosome concentration (number per unit cell volume). For example, ribosomal allocation can increase even if ribosome concentration remains constant, simply because the total protein concentration decreases. These distinctions are particularly important when interpreting fluorescence measurements from ribosome-labelled strains. In the following sections we examine how fluorescence relates to these quantities, first in bulk measurements and then at the single-cell level.

### B. Bulk fluorescence reports ribosomes per biomass, not ribosome allocation

Our fluorescence readouts rely on the ribosome-labeled strain of Pavlou et al. [9], which expresses GFPmut2 fused to the ribosomal protein RpsB from its native locus. Assuming that all ribosomal proteins are assembled in (active or hibernated) ribosomes, fluorescence quantifies ribosomes from GFP-tagged RpsB molecules. The total fluorescence *F* is hence proportional to the total amount of ribosomes it contains, *F* = *g R*, where *g* is the mean fluorescence per tagged ribosome.

As optical density (OD) is a measure of the dry mass *M*_dry_ [15] (Fig. S1) the fluorescence normalised by OD, *F/*OD ∝ *R/*OD = *r* reports ribosomes per dry mass. To emphasise the relation with ribosome allocation *ϕ*_*R*_,

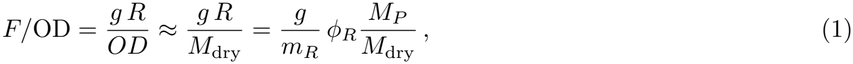

where *m*_*R*_ is the mass of proteins in a single ribosome. Thus, fluorescence per OD reports ribosome allocation *ϕ*_*R*_ only if both the protein content per OD, or equivalently the protein mass fraction *M*_*P*_ */M*_dry_, and the fluorescence per reporter *g* remains constant across conditions.

To examine how protein content per biomass varies across growth conditions, we first show published measurements of RNA and protein content from Dai *et al*. and Basan *et al*. [6, 7], normalizing to their respective glucose conditions, see Fig. 2. Along the nutrient-limited line (Fig. 2A-B), from the slowest growth rate (glutamate) to the fastest (rich defined medium), RNA per OD increases about 3.4-fold, while protein per OD stays within 0.*93–1*.20 of its value in glucose. The 4-fold change in ϕ_*R*_ thus comes mostly from RNA: the slope of RNA per OD against growth rate is about 85% of that of *ϕ*_*R*_ (Fig. 2B). Consistent with this, Basan et al. [7] show that across a broad range of growth rates, the dry mass per OD is approximately constant and protein remains a similar fraction of dry mass, such that protein per OD changes very little (Fig. S1).

**FIG 2.**
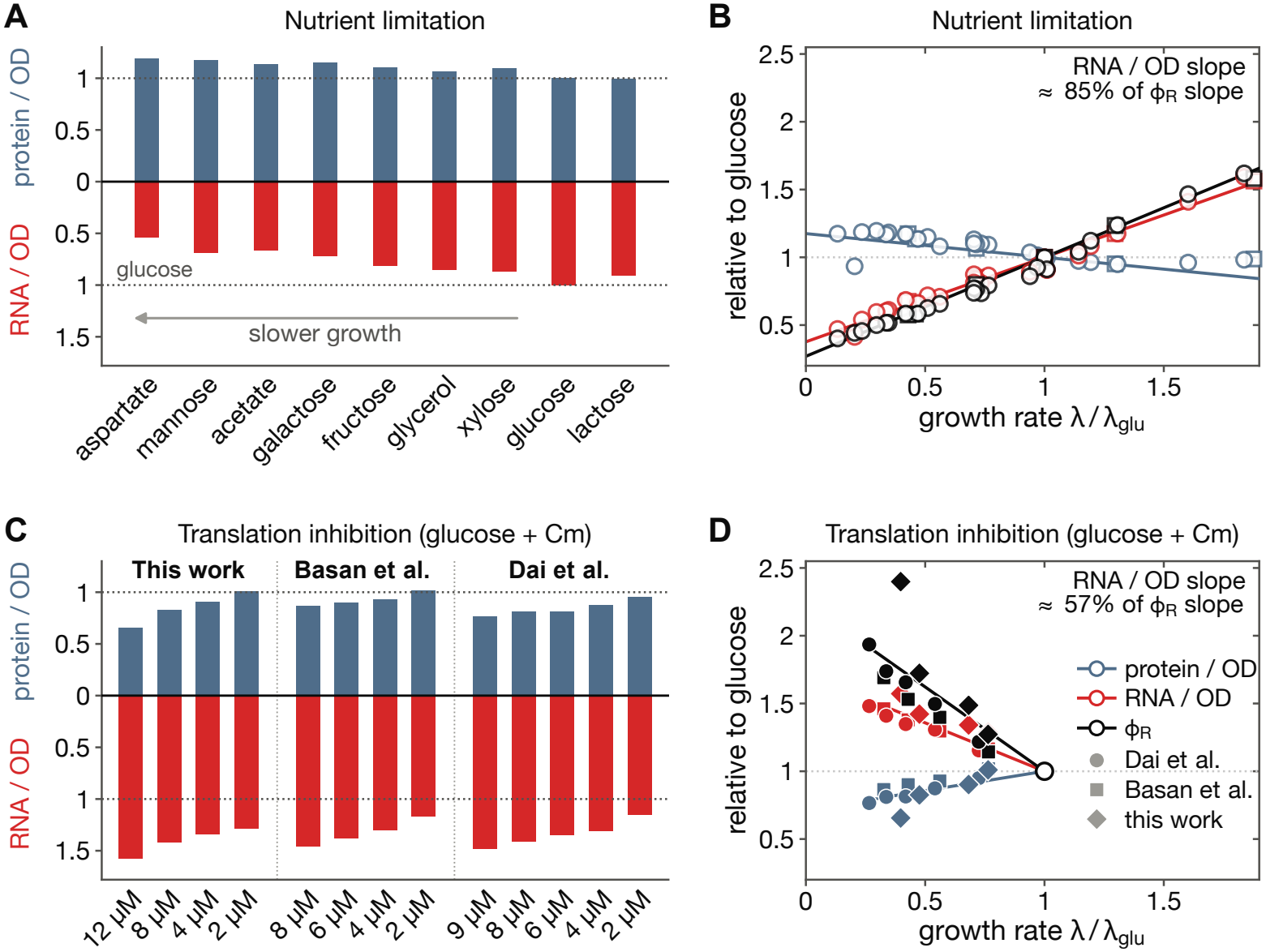
RNA drives ribosome allocation along the nutrient line, while total protein contributes more on translation inhibition. All quantities are relative to glucose without chloramphenicol (Cm), each dataset to its glucose condition. (A) Nutrient limitation. Protein per OD (blue, upwards) and RNA per OD (red, downwards) in subset of different carbon sources from Fig. 1, ordered by increasing growth rate *λ*; dotted lines at value of 1, representing the glucose level. Data from Dai *et al*. [6] and Basan *et al*. [7]. (B) Protein per OD, RNA per OD, and 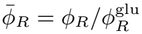 as a function of *λ/λ*_glu_ (circles, Dai *et al*. [6]; squares, Basan *et al*. [7]). Lines: least-squares fit constrained to pass through the glucose reference point. (C) Same representation as (A) for glucose with Cm at the indicated concentrations, for this work, Basan *et al*. and Dai *et al*. (D) Same as (B) for the Cm series (filled symbols; diamonds, this work); open circle, glucose without Cm. Lines: fits through the glucose point to the three datasets pooled. This work: mean of three biological replicates (*n* = 3), each first averaged over its samples and parallel cultures, relative to glucose without Cm. Along the nutrient-limited line the slope of RNA per OD is about 85% of that of *ϕ*_*R*_; under Cm it is about 57%, as protein per OD decreases.

The published data reveal a different situation under translation inhibition: as growth is slowed by chloramphenicol, RNA per OD increases, but over a comparable range of growth rates it changes less than along the nutrient line, while protein per OD decreases appreciably and thus contributes substantially to the rise of the RNA-to-protein ratio (Fig. 2C-D): the slope of RNA/OD is only about 57% of that of *ϕ*_*R*_. Since dry mass per OD remains approximately constant (Fig. S1), the increase in RNA content is accompanied by a corresponding decrease in other components, particularly proteins. For example, in Basan *et al*., at 8 µM chloramphenicol, RNA increases by 45 µg/OD while protein decreases by approximately the same amount. Consequently, the increase in ribosomal allocation, measured by RNA/protein, is greater than the increase in RNA/OD. In our data, *ϕ*_*R*_ increases almost 2.4-fold at 12 µM, compared with around 1.6-fold for RNA per OD, while protein per OD falls to 0.66 of its value in untreated glucose (Fig. 2C).

Since most RNA is ribosomal, Eq. (1) formally relates *F/OD* to direct measurements of RNA: RNA per OD reflects the ribosome content per OD, which is also what fluorescence per OD measures. It shows that *F/OD* is related to ribosome allocation *ϕ*_*R*_ via the protein mass fraction *M*_*P*_ */M*_dry_, i.e. through how protein content changes per OD. As shown above, this effect can be neglected when varying growth rates by nutrient condition, while we expect deviations between fluorescence per OD and ribosome allocation when inhibiting translation with chloramphenicol. Alternatively, ribosome allocation can be obtained directly from total bulk fluorescence *F* normalised by protein content: *F/M*_*P*_ = *g ϕ*_*R*_*/m*_*R*_. Since fluorescence is proportional to the ribosome amount *R*, it should remain a good proxy for ribosome amount (and for RNA) in all conditions, and *F/M*_*P*_ for ribosome allocation *ϕ*_*R*_, provided that *g* is constant across conditions. We will see that this holds only approximately under chloramphenicol, where *g* drops without a clear dose dependence. Consistent with this expectation, previously published bulk fluorescence measurements of the same RpsB-GFPmut2 strain in eight carbon sources [9] follow the nutrient-dependent trend of RNA per OD reported in the literature (Fig. 3A, triangles).

**FIG 3.**
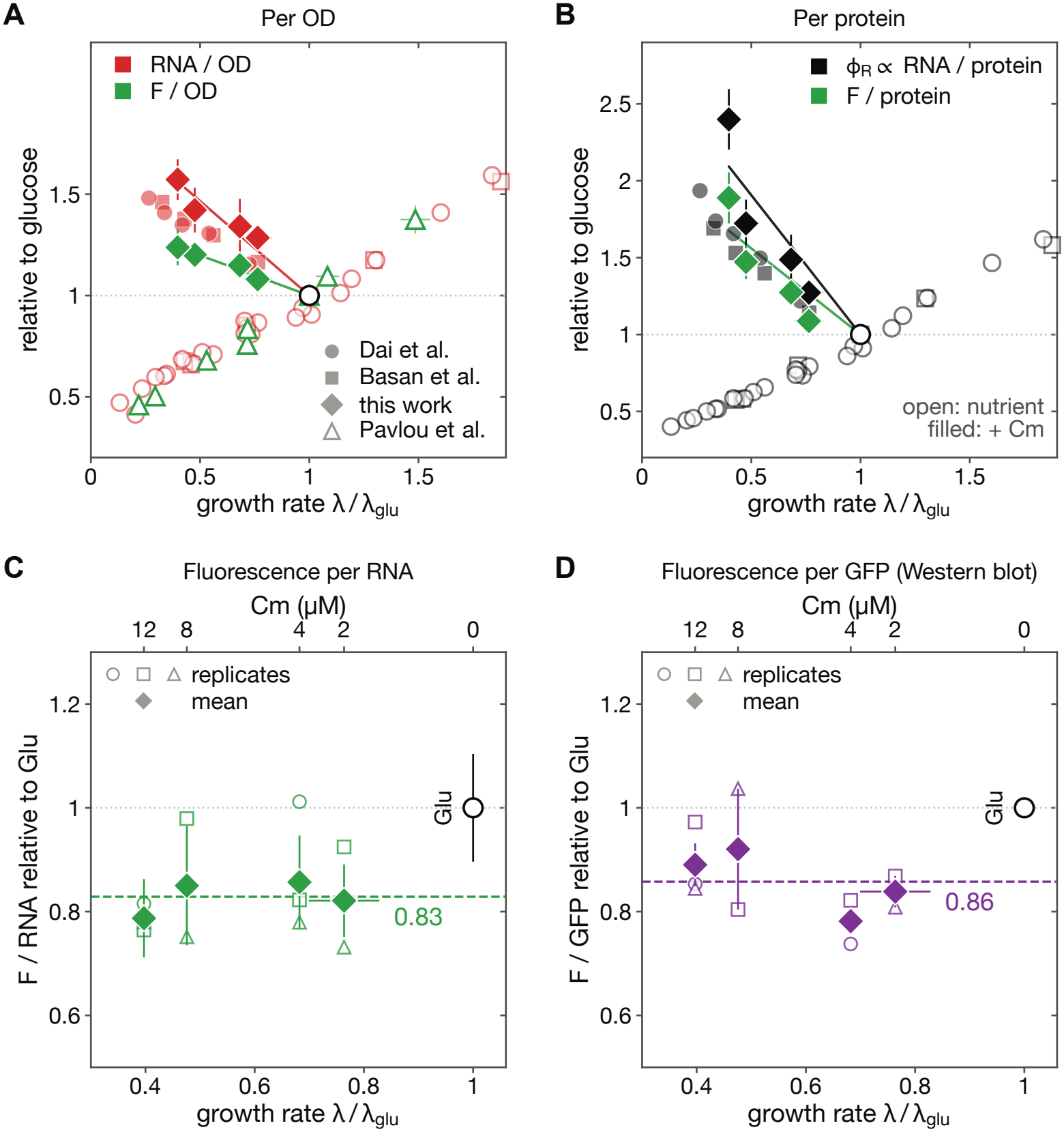
Bulk ribosome fluorescence tracks ribosome allocation once normalised by total protein, but reporter brightness decreases under chloramphenicol. All panels show ratios to glucose medium without chloramphenicol (Cm), plotted against *λ/λ*_*glu*_. This study: open black circle, glucose (*λ*_*glu*_ = 0.88 h^*−*1^); filled diamonds, 2, 4, 8 and 12 µM Cm. Colour indicates the quantity: RNA (red), *ϕ*_*R*_ (black), fluorescence *F* (green), Western blot (purple). Fluorescence is corrected for the medium blank. Dotted grey line: ratio = 1. (**A**) Fluorescence per OD_600_ of the RpsB-GFPmut2 strain (green) and RNA per OD_600_ (red). Open green triangles: batch fluorescence per OD of the same strain in eight carbon sources, from Pavlou et al. [9], normalised to their glucose condition; along the nutrient line, fluorescence per OD follows RNA per OD. Red circles and squares: RNA per OD from Dai et al. [6] and Basan et al. [7], each normalised to its own glucose condition; open symbols, nutrient limitation; filled symbols, translation inhibition with Cm. Lines: least-squares fits through the glucose point to the Cm doses of this study. (**B**) The same data normalised per protein: fluorescence per protein (green) and RNA per protein, *ϕ*_*R*_ (black; grey symbols, Dai et al. and Basan et al.). Lines as in (A). (**C**) Fluorescence per OD divided by RNA per OD. With a constant fluorescence per ribosome this ratio would stay at 1; instead it falls under Cm. Small open symbols: individual biological replicates (circle, square and triangle for replicates 1, 2 and 3). Diamonds: ratio of the replicate means. Dashed line: mean over the Cm doses, 0.83 (0.82, 0.86, 0.85 and 0.79 at 2, 4, 8 and 12 µM). (**D**) Fluorescence divided by the anti-GFP Western blot signal of the same sample (see Materials and Methods). Diamonds: mean over the replicates. Dashed line: mean over the Cm doses, 0.86 (0.84, 0.78, 0.92 and 0.89 at 2, 4, 8 and 12 µM). Error bars are standard error of the mean over biological replicates (*n* = 3; *n* = 2 for fluorescence at 2 and 8 µM) For ratios of two quantities (A to C), relative errors are added in quadrature. The uncertainty of the glucose reference is not included in the error bars of the other points; it is shown on the glucose point in (C) (about 10%, mostly from RNA). Along *x*, standard error of the growth rate.

We then measured bulk fluorescence of the reporter strain grown in glucose minimal media with increasing chloramphenicol concentrations (2 to 12 µM) (Fig. 3A), and concurrently measured RNA and total protein to compare fluorescence normalized by OD and by protein. RNA per OD increased up to 1.6-fold, in line with the literature, whereas fluorescence per OD increases more modestly, by only 1.1–1.2-fold (Fig. 3A). Normalising fluorescence by total protein instead of OD largely recovers the expected increase in ribosomal allocation: fluorescence per protein increased by up to 1.9-fold at 12 µM, against 2.4-fold for RNA per protein (Fig. 3B). The remaining gap is a factor of about 0.80, which could reflect a decrease in fluorescence per tagged ribosome (with respect to glucose), 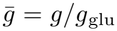, or a change in the relation between total RNA and the number of tagged ribosomes. From now on, we will denote quantities with bars when they are expressed relative to the glucose condition.

To tell these possibilities apart, we estimated 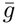 in two ways. First, we measured the ratio of the fluorescence to RNA, a proxy for fluorescence per ribosome. We observed a decrease of this ratio to 0.83 of its value in glucose without chloramphenicol, with no clear dependence on the chloramphenicol concentration (Fig. 3C). Assuming that RNA remains proportional to the number of tagged ribosomes (and that the fraction of RNA that is rRNA stay constant across conditions), this ratio estimates the relative fluorescence per reporter, 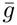. Second, from the same sample, we measured the abundance of RpsB–GFPmut2 by Western blot and used it to normalise the fluorescence. This provides an estimate of fluorescence per tagged protein, independently of its association in ribosomes, and makes no assumption about RNA. Normalizing fluorescence by the Western blot signal gives a consistent value, 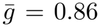 (Fig. 3D).

These two independent estimates indicate that the amount of tagged protein increases in proportion to RNA, which supports the assumption that both RNA and RpsB-GFPmut2 track the number of ribosomes. They also show that chloramphenicol reduces fluorescence per tagged ribosome by about 15-20%. The mechanism underlying this decrease remains unclear. Slower growth alone would be expected to increase the fraction of mature fluorescent reporters through reduced dilution, rather than decrease it.

Accounting for this change in reporter brightness, fluorescence per OD remains a good proxy for ribosomes per biomass. When normalized by total protein, fluorescence largely recovers the increase in ribosomal allocation under chloramphenicol. Thus the apparent discrepancy between fluorescence measurements and ribosome allocation under translation inhibition arises largely from the choice of normalisation rather than from a failure of the reporter itself.

### C. Fluorescence per cell volume remains nearly constant under translation inhibition

Bulk measurements depend on how the signal is normalised, whereas microscopy measures the fluorescence of each cell, and its concentration once the cell volume is inferred from the cell outline, without relying on OD or total protein. While bulk fluorescence of tagged ribosomes per OD and per protein increases proportionally to RNA (Fig. 3A,B), previous reports [10, 11] and our data (Fig. 4A,B) suggest that fluorescence per cell volume remains nearly constant across chloramphenicol concentrations. This apparent discrepancy can be understood by considering the relationship between ribosome abundance, cell volume, and biomass. For a sample containing *N* cells, the connection between bulk fluorescence *F*_bulk_ = *F/OD* and single-cell fluorescence can be approximated by (up to the dry mass per OD, which is nearly constant between conditions and cancels in the ratios to glucose)

**FIG 4.**
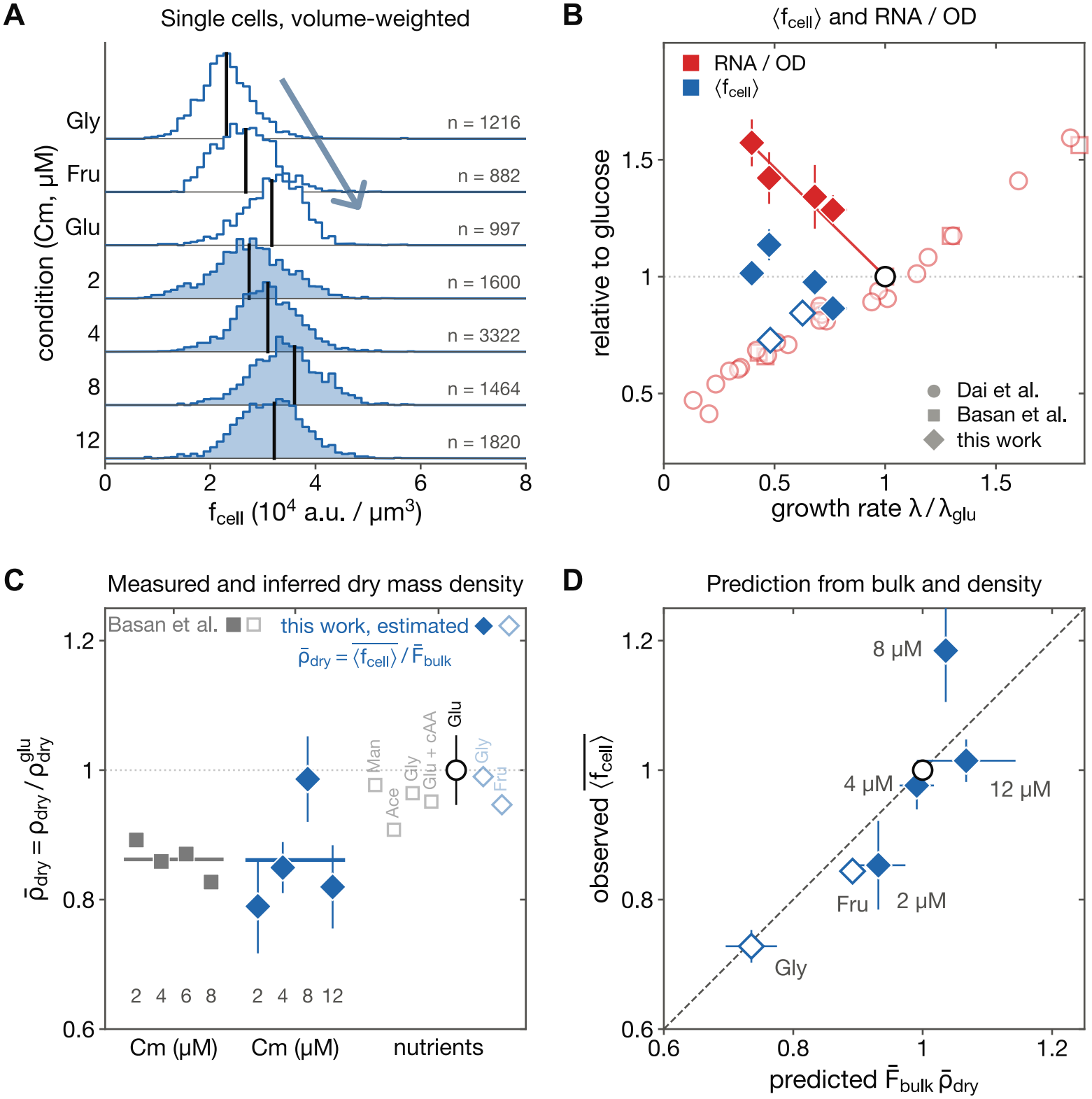
Cellular dry-mass density reconciles bulk and single-cell ribosome fluorescence measurements. In all panels, open symbols or histograms are conditions without Cm and filled ones conditions with Cm. (**A**) Distributions of the fluorescence per cell volume, *f*_cell,*i*_, of isolated RpsB-GFPmut2 cells in glycerol (Gly), fructose (Fru) and glucose (Glu) minimal medium, and in glucose with 2, 4, 8 and 12 µM Cm. Each cell is weighted by its volume. Black lines: ⟨*f*_cell_⟩ (Eq. 3), computed for each biological replicate and averaged over the three replicates. *n*, number of cells over all replicates. Arrow: increasing growth rate along the nutrient series. (**B**) Ratios to glucose without Cm as a function of *λ/λ*_glu_, as in Fig. 3A. Blue: ⟨*f*_cell_⟩ from (A). Along the nutrient series single-cell fluorescence follows RNA/OD; with Cm it stays close to its value in glucose while RNA/OD increases. (**C**) Relative dry-mass density, 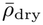. Grey squares: Basan *et al*. [7], computed as dry mass per OD divided by the product of cell number per OD and cell volume, in glucose with 2, 4, 6 and 8 µM Cm; faded open squares, other media without Cm (Man, mannose; Ace, acetate; Gly, glycerol; Glu + cAA, glucose with casamino acids). Blue diamonds: estimate from this study, 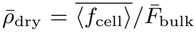, at 2, 4, 8 and 12 µM Cm; faded open diamonds, glycerol and fructose. Horizontal lines: means over the Cm concentrations (0.86 in both cases). Black open circle: glucose. (**D**) Observed 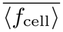 against the prediction 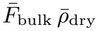, with 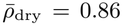 for all Cm concentrations (mean of the values of Basan *et al*. in C) and 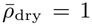 for glycerol and fructose. No parameter is fitted. Dashed line: *y* = *x*. The root-mean-square deviation over the six conditions other than glucose is 0.07. Error bars are standard error of the mean over biological replicates (*n* = 3), with relative errors added in quadrature for ratios.

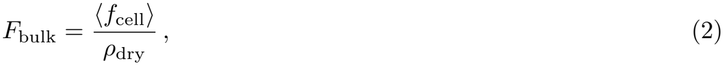

where

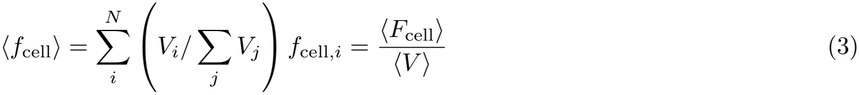

denotes the volume-weighted average of the single-cell fluorescence concentration *f*_cell,*i*_ (i.e., the fluorescence per cell *F*_cell,*i*_ divided by the cell volume *V*_*i*_), and *ρ*_dry_ = *M*_dry_*/*(*N* ⟨*V*⟩) is the cellular dry-mass density. In other words, assuming that the fluorescence of each cell is proportional to its ribosome content, *f*_cell,*i*_ = *g* [*R*]_*i*_, where [*R*]_*i*_ = *R*_cell,*i*_*/V*_*i*_ is the ribosome concentration of cell *i*. The fluorescence measured at the single-cell level then satisfies ⟨*f*_cell_⟩ = *g*⟨[*R*]⟩ = *g* ⟨*R*_cell_⟩ */* ⟨*V*⟩ = *g r ρ*_dry_, where ⟨[*R*]⟩ is the volume-weighted mean of [*R*]_*i*_ (as in Eq. 3), ⟨*R*_cell_⟩ = *R/N* is the average number of ribosomes per cell, with *R* the total number of ribosomes in the sample, and *r* = *R/M*_dry_ is the number of ribosomes per dry mass. By contrast, the bulk fluorescence normalized by OD is *F*_bulk_ = *g r*, see Eq. (1), which differs from the single-cell fluorescence only by the factor *ρ*_dry_.

Neither *F*_bulk_ nor ⟨*f*_cell_⟩ is the allocation *ϕ*_*R*_. Using Eq. (1) we obtain

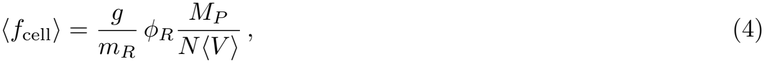

which implies that fluorescence from individual cells is a good proxy for *ϕ*_*R*_ only when the protein concentration per cell *M*_*P*_ */*(*N* ⟨*V* ⟩) (and *g*) remains unchanged between conditions, just as fluorescence per OD is informative for ribosome allocation only when *P* per OD stays constant, see Eq. (1). Therefore, bulk fluorescence per biomass and fluorescence per cell volume differ by the cellular dry-mass density.

In order to test these predictions, we extend our analysis to the single-cell level; we imaged the RpsB-GFPmut2 strain in glycerol, fructose and glucose minimal media, and in glucose supplemented with 2 to 12 µM chloramphenicol. We quantified the volume-weighted distribution of single cell fluorescence per volume *f*_cell,*i*_ (Fig. 4A) and its volume-weighted average ⟨*f*_cell_⟩ as defined in Eq. (3) as a function of the growth rate (Fig. 4B). Along the nutrient series, 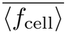 (bar symbols denotes values relative to the glucose condition) increases with growth rate, reaching 0.72 (glycerol) and 0.89 (fructose), close to the literature RNA per OD. Under chloramphenicol treatment, however, *f*_cell_ and 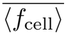 do not show a clear trend and remains nearly constant (Fig. 4A-B), contrary to the trend shown by RNA/OD. Thus, the increase in ribosomal content per biomass observed in bulk measurements (Fig. 3A) is largely absent from single-cell fluorescence per inferred cell volume.

Figures 4A-B seem to contradict the bulk results, where fluorescence per OD follows RNA/OD up to the factor 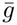(Fig. 3A-C). However, bulk and single-cell fluorescence do not measure the same quantity but differ only by the density *ρ*_dry_. To test whether changes in cellular density could explain our observations, we reanalyzed published measurements from Basan *et al*. [7]. In their experiments, dry mass per volume *ρ*_dry_, computed from dry mass per OD, cells per OD, and cell volume, is nearly constant along nutrient conditions but decreases with chloramphenicol to an average of 0.86 of its value in untreated glucose (Fig. 4C). Although these measurements were performed in a different *E. coli* strain (NCM3722), they provide a reference for the magnitude of density changes under translation inhibition.

We compared these published density measurements with the relative ratio between our single cell and bulk fluorescence measurements, *ρ*_dry_ = ⟨*f*_cell_⟩*/F*_bulk_. Under chloramphenicol treatment, this value, normalized to its respective value in untreated glucose 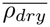, decreases to an average of 0.86, in close agreement with the density value of 0.86 reported by Basan *et al*. (Fig. 3C). Along the nutrient series, *ρ*_*dry*_ is 0.94 (glycerol) and 0.97 (fructose), compared with published density ratios of 0.91 and 0.94 at similar growth rates. Thus, the difference between bulk and single-cell fluorescence is consistent with the changes in cellular dry mass density measured independently in the literature.

We further tested this relationship by predicting the single-cell fluorescence from our bulk measurements, 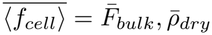, using a single density ratio 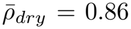 for all Cm doses (the mean of the published values at 2-8 µM) and 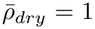 along the nutrient series. The predicted fluorescence agrees with the observed single-cell values within about two standard errors in the six conditions other than the glucose reference, with a root-mean-square deviation of 0.07 (Fig. 4D). This agreement is obtained without fitting parameters, but relies on the assumption that our strain undergoes density changes comparable with those reported by Basan *et al*.

Taken together, the bulk and single-cell results separate three quantities that are often used interchangeably. Under chloramphenicol, ribosome allocation *ϕ*_*R*_ increases strongly. Ribosomes per dry mass increase less, because part of the rise in *ϕ*_*R*_ comes from the loss of protein (Fig. 3A-B). Ribosome concentration increases even less, because the dry-mass density decreases as well. The increase of *ϕ*_*R*_ along the translation inhibition line is thus carried largely by the dilution of proteins rather than by additional ribosomes, and a readout of ribosome concentration, such as single-cell fluorescence, can hardly see it. Along the nutrient series, where the density is constant, ribosome concentration follows the growth law on the nutrient line, consistently with the population averages of mother machine experiments [9].

## III. DISCUSSIONS

Fluorescent reporters fused to ribosomal proteins are an appealing way to study ribosome content across growth conditions and at the single-cell level. However, their interpretation depends critically on the choice of normalisation. Fluorescence per optical density reports ribosomes per biomass, whereas fluorescence per inferred cell volume provides a proxy for ribosome concentration. Neither directly measures ribosomal allocation *ϕ*_*R*_, the fraction of the proteome invested in ribosomal proteins. For these fluorescent measurements to track ribosomal allocation across conditions, fluorescence per reporter must remain constant or be corrected for, and either protein content per biomass (for bulk measurements) or protein concentration (for microscopy) must remain approximately constant. Along the nutrient-limited line, protein content per biomass and cellular dry-mass density vary relatively little, explaining why ribosome reporters can reproduce the ribosome growth law under changes of the nutrient quality [9, 10]. Under translation inhibition, however, protein content per biomass decreases, while published measurements also indicate a decrease in cellular dry-mass density. Consequently, the increase in ribosomal allocation is substantially attenuated in fluorescence per biomass and per inferred cell volume.

We also find that the fluorescence per tagged RpsB-GFPmut2 protein decreases by about 15-20% under chloramphenicol, as estimated independently by normalising fluorescence by total RNA and by the amount of fusion protein measured by Western blot. We could not definitively establish the cause of this decrease, but we hypothesise that it may reflect the known reduction in GFP fluorescence under acidic conditions. Slower growth alone would be expected to increase the fraction of mature GFP through reduced dilution, rather than decrease it. Although this change in reporter brightness contributes to the discrepancy between fluorescence and ribosomal allocation, its effect is smaller than that of normalisation. Fluorescence normalised by total protein largely recovers the increase in ribosomal allocation under chloramphenicol (Fig. 3B), while combining bulk fluorescence with published estimates of cellular dry mass density predicts single-cell fluorescence without free parameters (Fig. 4D).

Normalising by protein recovers allocation, and this holds for other reporters as well. In Zodage *et al*. [10], LacZ expressed from an rRNA promoter and quantified as a fraction of total protein follows the RNA-to-protein ratio under chloramphenicol: being a per-protein quantity, it reports allocation. The same work compares the fluorescence per volume of an mChartreuse-LacZ fusion with this per-protein LacZ readout, and interprets their divergence as a loss of fluorescence per reporter. The two readouts, however, differ in their normalization by the cellular protein concentration, which decreases with chloramphenicol. Their divergence may therefore come from both protein dilution and a genuine reduction in fluorescence per reporter. A similar consideration may also be relevant to the decrease of fluorescence per cell area observed in mother machine experiments after the addition of chloramphenicol [11]. These observations show that fluorescence per cell volume or area cannot be used as a direct proxy of the RNA-to-protein ratio under translation inhibition; our analysis suggests that part of the discrepancy comes from the choice of normalisation, in addition to changes in reporter brightness.

Other reporters may behave differently. Transcriptional reporters measure promoter activity, not directly ribosomes. The synthesis of ribosomal proteins is regulated at the translational level: when produced in excess of rRNA, specific ribosomal proteins repress the translation of their own operon [16], and RpsB represses the expression of the *rpsB-tsf* operon [17]. A reporter driven by a ribosomal-protein promoter therefore follows the transcription of these genes, whereas fluorescence-tagged ribosomal subunits are susceptible to translation regulation; rRNA promoters are not subject to this feedback. Under translation inhibition the two can diverge, which could explain an observation of Zodage *et al*. [10]: LacZ per total protein is proportional to the RNA-to-protein ratio under chloramphenicol when *lacZ* is expressed from an rRNA promoter, but not when it is expressed from the native *rpsB* operon. The authors proposed premature transcription termination as a cause; RpsB-mediated translational feedback and its effects on downstream gene expression offer an additional possibility. Moreover, translation inhibitors lower the transcription capacity of the cell [8] and reduce the full-length output of long transcripts more than that of short ones [8, 18], so that the output of reporters with long coding sequences can change for reasons unrelated to ribosomes. Among the available options, translational fusions incorporated into ribosomes come closest to counting ribosomes, provided their fluorescence per tagged protein is calibrated across conditions.

**FIG 5.**
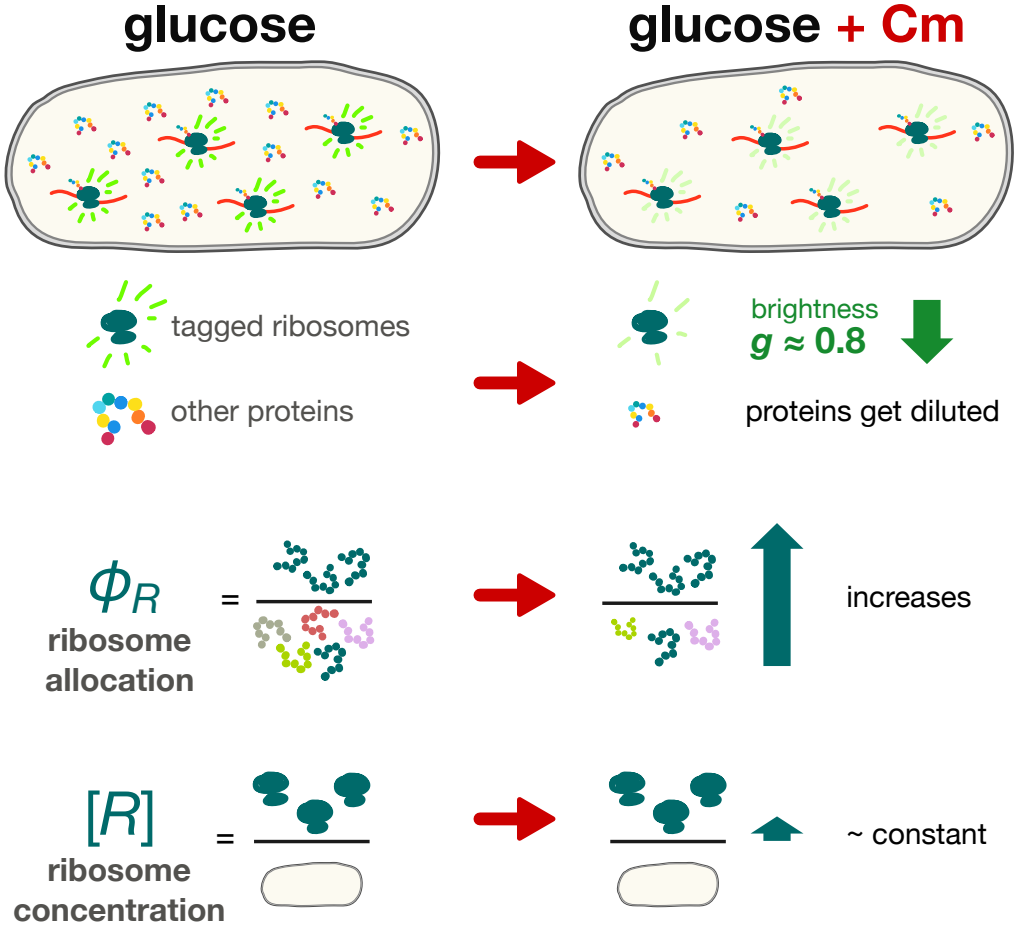
Summary of the effects of sub-lethal chloramphenicol (Cm) on ribosome reporters. Cell volume and the number of ribosomes change little, whereas the other proteins are diluted (less protein per biomass and a lower dry-mass density). Ribosome allocation *ϕ*_*R*_, the ribosome fraction of the proteome, therefore increases, while the ribosome concentration [*R*] (ribosomes per cell volume) rises only modestly. The fluorescent tag is slightly dimmer under Cm (brightness *g* ≈ 0.8), which affects bulk and single-cell fluorescence alike. Fluorescence normalised by protein reports *ϕ*_*R*_, whereas fluorescence per volume reports [*R*]; both measurements depend on reporter brightness.

In practice, we suggest stating which quantity a reporter measures, allocation, ribosomes per biomass or ribosome concentration, and choosing the normalisation accordingly. In bulk, a protein assay on the same sample is enough to measure allocation, and the brightness per tag can be calibrated once against RNA or by Western blot. In single cells, allocation requires an estimate of protein content or dry mass per cell, for instance by quantitative phase imaging; a constitutive fluorescent reporter is not a neutral normaliser, since its abundance can also change with proteome sector allocation.

## IV. MATERIALS AND METHODS

### Strains and growth media

Both strains used in this study were derived from *Escherichia coli* K-12 BW25113 and carry a deletion of *fhuA* (Δ*fhuA)*. The control strain (CP050) is referred to as WT. The ribosome-reporter strain (AP030), referred to as Rib, carries GFPmut2 fused to the ribosomal protein RpsB (*rpsB* -LEI-GFPmut2). The Rib strain also carries a second reporter, mScarlet-I fused to ArgG (*argG* -LEI-mScarlet-I), which was not used in this study. Both strains were obtained from Pavlou et al. [9]. M9 minimal medium was prepared as described previously [19]. The final medium contained 47.8 mM Na_2_HPO_4_, 22.0 mM KH_2_PO_4_, 18.7 mM NH_4_Cl, 8.6 mM NaCl, 2 mM MgSO_4_, 0.1 mM CaCl_2_, 20 *µ*g mL^*−*1^ tryptophan and 10 µg mL^*−*1^ thymine. It was supplemented with 0.5% (w/v) of the carbon source (glucose, fructose or glycerol). Where indicated, chloramphenicol was added to glucose medium at final concentrations of 2, 4, 8, or 12 *µ*M.

### Growth conditions and growth rate determination

Prior to experiments, individual colonies were inoculated into 5 mL LB medium and grown for ≥3 h at 37 °C. Cultures were then diluted into 5 mL M9 minimal medium supplemented with defined carbon sources (and antibiotics, where indicated) and grown until early exponential phase, without exceeding an OD_600_ of 0.3. Cells were subsequently diluted to an OD_600_ of 10^*−*4^ in 20 mL of the same medium in the ChiBio bioreactors [20] and grown at 37 °C, with magnetic stirring set to 0.25 (on the Chi.Bio scale from 0 to 1) to provide mixing and passive aeration. The reactors were operated in turbidostat mode with a target OD_600_ of 0.3, so that once the cultures reached this value, it was held constant by automatic dilution with fresh medium. This maintained the cultures in steady-state exponential growth [21] while providing enough culture for all measurements, so that all readouts (RNA, protein, western blot and microscopy) were obtained from the same culture under identical growth conditions. Each condition was examined in three independent biological replicates, corresponding to independently grown reactor cultures. Cultures were held at this OD_600_ for at least two doubling times before sample collection began. Growth rates were calculated from the instantaneous growth rate, obtained as the derivative of the log-transformed OD_600_ over time, *d*(log OD_600_)*/dt*. The growth rates reported in this work corresponds to the average instantaneous growth rate between OD_600_ = 0.15 and the first time the culture reached OD_600_ = 0.30, i.e., before turbidostat dilution started.

### Optical density and bulk fluorescence measurements

For each sample, OD_600_ was measured with a spectrophotometer, and absorbance at 600 nm and GFP fluorescence were measured on a Synergy H1 plate reader (BioTek), using black, flat-bottom 96-well polystyrene plates with a µClear bottom (Greiner CELLSTAR) containing 170 µL per well. Absorbance was read at 600 nm with 8 measurements per data point and a 100 ms delay. GFP fluorescence was read from the bottom with excitation at 485 nm and emission at 528 nm, a gain of 100, a xenon flash lamp at high energy, a read height of 7 mm, 10 measurements per data point and a 100 ms delay. Both readings were blank-corrected by subtracting the values of medium alone.

### Total RNA and protein quantification

Samples for RNA, protein and fluorescence measurements were taken as aliquots of the same reactor culture at the same time point. RNA and protein quantification was performed as previously described [22], with slight modifications. Briefly, for RNA quantification, 2 mL of bacterial culture was collected by centrifugation (8000rpm, 3 min, 25 C), and the cell pellet was stored at − 80 °C. The frozen pellet was thawed at room temperature, resuspended in 600 µL of 0.7 M HClO_4_, vortexed, and centrifuged (8000rpm, 3 min, 25 C). The pellet was digested with 300 µL of 0.3 M KOH for 60 min at 37 °C. The extract was neutralised with 100 µL of 3 M HClO_4_ and centrifuged (8000rpm, 3 min, 25 C). The supernatant was collected, and the pellet was washed twice with 550 µL of 0.5 M HClO_4_, with the same centrifugation conditions. The final 1.5 mL of combined supernatant was centrifuged again (8000rpm, 3 min, 25 C), and the absorbance at 260 nm was measured in a UV-Star plate on a Synergy plate reader, using the same acid matrix without sample as the blank. RNA concentration was calculated from the absorbance at 260 nm using the conversion factor of 31 µg mL^*−*1^ per absorbance unit, which is based on a molar extinction coefficient of 10.5 mM^*−*1^ cm^*−*1^ and an average nucleotide residue mass of 324 g mol^*−*1^ [22] , Absorbance measurements were corrected to an optical path length of 1 cm before converting to RNA concentration.

Total protein was quantified by the bicinchoninic acid (BCA) assay in 96-well microplates [23]. For each sample, 3 mL of culture was harvested by centrifugation (8000rpm, 3 min, 25 C), washed with 1 mL of water, and the cell pellet was stored at − 80 °C. The frozen pellet was thawed at room temperature and resuspended in 20 µL of Milli-Q water and 10 µL of 3 M NaOH. Samples were heated at 100 °C for 5 min and cooled to room temperature. The lysate was diluted to 300 µL with Milli-Q water. Samples (25 µL) and BSA standards prepared in 0.1 M NaOH were mixed with 200 µL of BCA working reagent, incubated at 37 °C for 30 min in a 96-well plate, and the absorbance was measured at 562 nm. Protein concentrations were determined from a blank-corrected BSA standard curve.

For both RNA and protein, the concentrations obtained (µg mL^*−*1^) were multiplied by the volume of the measured solution (1.5 mL of combined supernatant for RNA and 0.3 mL of lysate for protein) to obtain the total mass recovered. This mass was divided by the volume of culture harvested (2 mL for RNA and 3 mL for protein) and by the OD_600_ of the culture, yielding values in 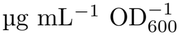. Each condition was measured in 3 biological replicates (independent reactor cultures), each with 3 technical replicates.

### Conversion between the RNA-to-protein ratio and the ribosome mass fraction

Ribosome allocation is reported as the ribosome protein mass fraction *ϕ*_*R*_ = *M*_*R*_*/M*_*P*_ , where *M*_*P*_ is the total protein mass and *M*_*R*_ the mass of the ribosome-*affiliated* proteins [2, 3]. The experimentally accessible quantity is the RNA-to-protein ratio *M*_RNA_*/M*_*P*_ , obtained as described above. Ribosome allocation is obtained via a conversion factor *C*, which, following Scott *et al*. [2], is expressed as a product of three factors determined by the RNA and protein composition of the ribosome,

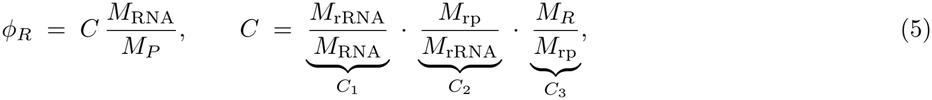

where *M*_rRNA_ is the total rRNA mass and *M*_rp_ the total mass of ribosomal proteins.

The first factor, *C*_1_, is the mass fraction of rRNA among total cellular RNA, considered to be constant under nutrient conditions supporting moderate to fast growth [24, 25]. The second, *C*_2_, follows from ribosome stoichiometry knowing the amount of rRNA nucleotides and of amino acid residues (with mean masses of 324 Da per nucleotide and ≈ 108 Da per residue) in a 70S ribosome. The third, *C*_3_, accounts for different definitions of the ribosomal sector. If it is defined as a pure ribosomal sector, then *M*_*R*_ = *M*_rp_ is the mass of ribosomal proteins only, as done in this paper for the sake of simplicity; if it includes ribosome-affiliated proteins, this factor includes proteins that are regulated as ribosomal ones. The conversion factor *C* is taken to be independent of condition over the range of chloramphenicol concentrations used here (0–12 *µ*M) [2]. Values in *E. coli* can be found in [3].

### Western blot experiments

For immunoblotting, 750 µL of fresh culture was harvested by centrifugation (12,000 rpm, 2 min, 25 C), the supernatant was removed, and the pellet was frozen. Pellets were resuspended in 50 µL of 2× Laemmli buffer, heated at 95 °C for 5 min, and centrifuged (14,000 rpm, 10 min, 25 C). The supernatant was collected, and 5 µL of extract per lane was separated on a 4–12% Bis-Tris polyacrylamide gel (Bio-Rad) in TGS running buffer at 150 V for 50 min, alongside 5 µL of prestained molecular weight markers (Thermo Scientific). Since identical culture volumes were processed and resuspended in the same volume of buffer, each lane corresponded to the same initial culture volume (750 µL), rather than the same total protein mass. Proteins were transferred onto a nitrocellulose membrane using a Trans-Blot Turbo Transfer System (Bio-Rad) at 1.3 A and 25 V for 7 min, and transfer was visually checked by inspecting the prestained markers. Membranes were blocked for 10 min in PBS containing 0.05% Tween-20 (PBS-T) and 5% milk, then incubated overnight at 4 °C under agitation with a mouse anti-GFP primary antibody (BioLegend, cat. no. 902601; 1:1000 in PBS-T with 5% milk). Membranes were rinsed three times with TBS and washed twice for 5 min under agitation, then incubated for 1 h at room temperature under agitation with an HRP-conjugated goat anti-mouse IgG secondary antibody (BioLegend, cat. no. 405306; 1:10,000 in PBS-T with 5% milk), followed by the same washing steps. Bands were revealed with SuperSignal West Pico PLUS chemiluminescent substrate (Thermo Fisher Scientific, cat. no. 34577; luminol/enhancer and stable peroxide solutions mixed 1:1) and imaged on an Amersham Imager 600 (GE Healthcare) with an exposure time of 5 s. Band intensities were quantified using the Gel Analyzer tool in Fiji [26]. In Fig. 3D, fluorescence and Western blot were measured on the same cultures. Because both measurements used fixed culture volumes, no OD normalisation was needed. The fluorescence-to-Western-blot ratio was normalised to the corresponding untreated glucose ration within each biological replicate. Small open symbols: individual replicates (replicate 3 is the mean of two lanes).

### Sample preparation and microscopy

After two doubling times at the target OD in turbidostat mode, about 100 µl of cell culture was taken from the reactors and diluted in 100 µl of growth medium. A 2 µl aliquot was placed in between the glass bottom of a FluoroDish and a 1.5% agarpad. Both the dilution medium and the agar pad contained the carbon source and, where applicable, the chloramphenicol concentration used for cell growth. All steps were performed on surfaces pre-warmed to 37 °C to minimise temperature shock. Cells were imaged in fluorescence and brightfield on an EVOS M7000 inverted microscope (Thermo Fisher Scientific) with humidity and temperature chamber set at 60% and 37 °C respectively, using a 60× oil-immersion Nikon objective (NA 1.45). Fluorescence images were acquired using identical settings across all conditions (EVOS GFP light cube, excitation 482/25 nm, emission 524/24 nm, LED intensity 0.005, exposure time 0.1028 s, and gain 2.1). For each biological replicate three technical replicates were imaged, with 10–15 fields of view acquired per technical replicate and focus adjusted manually. Image acquisition for all three technical replicates was completed within 10 min of sampling.

### Image analysis

To correct for inhomogeneities in the illumination field, we estimated a flat-field image of the microscope using the BaSiC plugin in Fiji [27]. BaSiC estimates the illumination profile retrospectively from a set of images, without dedicated reference samples, assuming that the illumination pattern is shared by all images while the cell positions vary between them. The flat-field was estimated from a stack of 47 fluorescence images of the Rib strain acquired with the same acquisition settings as the experimental images. Each raw fluorescence image was then divided pixel-wise by the flat-field image. Local background was estimated using the rolling-ball algorithm implemented in `scikit-image` (`skimage.restoration.rolling_ball`, radius of 20 px) and subtracted from the flat-field-corrected fluorescence images.

Cells were segmented in the brightfield channel using Cellpose-SAM [28]. The pretrained `cpsam` model did not give reliable masks on our brightfield images, so we fine-tuned it on our own data: 20 fields of view were manually annotated in the Cellpose graphical interface and used for training through its built-in training option. All brightfield frames were then segmented with the resulting model using a custom Python notebook.

Because the brightfield and fluorescence channels are laterally offset, the fluorescence images were also segmented independently, using the Omnipose Python package [29] with the pretrained `bact_fluor_omni` model. The offset was determined for each field of view by comparing the centroids of the brightfield and fluorescence masks, and the resulting *x*–*y* translation was applied to the fluorescence image so that the brightfield masks aligned with it. The fluorescence masks were used only to determine this offset; all reported features were extracted with the brightfield masks, using `regionprops (scikit-image)` on the aligned fluorescence images. The pixel size was 0.103 µm.

Segmented objects were filtered in two steps. First, because the segmentation occasionally identifies non-cell objects, such as debris on the agarose pad or cell fragments, and can merge neighbouring cells into a single object, only objects with a projected area between 1.25 and 10 µm^2^ were retained. Second, to restrict the analysis to isolated cells, we computed for each object the minimum pixel-to-pixel distance to any other segmented object using a Euclidean distance transform (`scipy.ndimage.distance_transform_edt`), and discarded objects with a neighbour within 6 px (0.62 µm) as well as objects whose masks touched the image boundary. These distances were computed using all segmented objects, including those rejected by the size filter, so that debris and merged objects still counted as neighbours. A cell was analysed only if it passed the size filter, had no neighbour within 6 px and did not touch the image boundary; all single-cell data reported here come from this set.

### Single-cell fluorescence per volume

For each segmented cell *i* we use the total fluorescence *F*_*i*_ and the major and minor axes of the fitted ellipse, *L*_*i*_ and *W*_*i*_, defined by the second moments of the segmentation mask 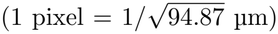. We estimated cell volume by approximating each bacterium as a cylinder with hemispherical caps, 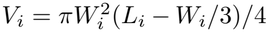. Fig. 4A shows the distributions of *f*_cell,*i*_ = *F*_*i*_*/V*_*i*_, weighted by the cell volumes *V*_*i*_. For each biological replicate we pool the cells of all its technical replicates and compute the population value ⟨*f*_*cell*_ ⟩= ∑_*i*_ *F*_*i*_*/* ∑_*i*_ *V*_*i*_ (Eq. 3), the single-cell counterpart of a bulk measurement.

## V. ACKNOWLEDGMENTS

This work was supported by the Fondation pour la Recherche Médicale (FRM) [PhD fellowship grant number ECO202406019121 to M.P.S.]. L.C. acknowledges support from the ANR (French National Research Agency), Grant No. ANR-21-CE45-0009. A.L.N. was supported by the Impulscience project PHYBION of the Bettencourt Schueller Foundation. We thank Hidde de Jong for sharing the *E. coli* strains used in this work, Peter Voyvodic and Philippe Fuchs for helpful discussions on the biochemical assays and plate-reader measurements.

## VI. SUPPLEMENTARY INFORMATION

**TABLE S1.** Published RNA and protein measurements from Dai et al. [6] and Basan et al. [7], used in Figs. 1- 3. *E. coli* NCM3722 in MOPS-buffered medium (Dai *et al*. [6]; Basan *et al*. [7]) with the carbon and nitrogen sources listed; RDM, rich defined medium; cAA, casamino acids; Cm, chloramphenicol. Protein and RNA in µg per ml per OD_600_, mean ± standard error as reported for Dai *et al*. (SI Tables 3 and 5); for Basan *et al*. (Appendix Table S4) the error type is not stated. RNA/protein in µg/µg, as printed by Dai *et al*. and computed here from RNA and protein for Basan *et al*. Growth rates are reported without error. Symbols as in Fig. 1: circles, Dai *et al*.; squares, Basan *et al*.; open, nutrient series; filled, + Cm, light to dark with dose; colour, medium with a Cm series (grey otherwise). ^*†*^Also the Cm = 0 point of the Cm series in the same medium. ^*∗*^Not included in the nutrient-line fit. ^*‡*^The RNA/protein value printed in the source (0.394) differs from the ratio of the printed RNA and protein (129/319 = 0.404); for all other rows of Dai et al. the two agree within 0.001. The printed value is used here and in Fig. 1.

| Growth condition | λ | Protein | RNA | RNA/protein | Symbol |
|  | (h<sup>−1</sup>) | (µg ml<sup>−1</sup> OD<sub>600</sub><sup>−1</sup>) |  | (µg/µg) |  |
|---|---|---|---|---|---|
| **Dai *et al.* 2016, nutrient series** |  |  |  |  |  |
| RDM + 0.2% glucose + 10 mM NH<sub>4</sub>Cl<sup>†</sup> | 1.8 | 327 ± 9.3 | 156 ± 4.2 | 0.476 | ○ |
| RDM + 0.2% glycerol + 10 mM NH<sub>4</sub>Cl | 1.57 | 320 ± 6.5 | 138 ± 1.2 | 0.431 | ○ |
| 0.2% glucose + cAA + 10 mM NH<sub>4</sub>Cl | 1.28 | 316 ± 10.5 | 115 ± 3 | 0.364 | ○ |
| 0.2% lactose + cAA + 10 mM NH<sub>4</sub>Cl | 1.17 | 321 ± 4.1 | 106 ± 2.2 | 0.330 | ○ |
| 10 mM glucose-6-phosphate + 10 mM gluconate + 10 mM NH<sub>4</sub>Cl | 1.12 | 324 ± 1.5 | 99.1 ± 0.2 | 0.306 | ○ |
| 0.2% glucose + 10 mM NH<sub>4</sub>Cl<sup>†</sup> | 0.98 | 333 ± 4.4 | 97.9 ± 0.4 | 0.294 | ○ |
| 0.2% lactose + 10 mM NH<sub>4</sub>Cl | 0.99 | 331 ± 8.7 | 88.7 ± 1.5 | 0.268 | ○ |
| 0.2% arabinose + 10 mM NH<sub>4</sub>Cl | 0.95 | 338 ± 5.3 | 91.9 ± 3.2 | 0.272 | ○ |
| 0.2% mannitol + 10 mM NH<sub>4</sub>Cl | 0.92 | 345 ± 2.3 | 87.3 ± 0.7 | 0.253 | ○ |
| 0.2% xylose + 10 mM NH<sub>4</sub>Cl | 0.75 | 364 ± 14.1 | 84.8 ± 0.5 | 0.233 | ○ |
| 40 mM sodium pyruvate + 10 mM NH<sub>4</sub>Cl | 0.72 | 367 ± 7.9 | 79.3 ± 3.2 | 0.216 | ○ |
| 20 mM succinate + 10 mM NH<sub>4</sub>Cl | 0.7 | 365 ± 8 | 82.1 ± 0.9 | 0.225 | ○ |
| 0.2% glycerol + 10 mM NH<sub>4</sub>Cl | 0.69 | 377 ± 4.2 | 85.6 ± 1.4 | 0.227 | ○ |
| 0.2% fructose + 10 mM NH<sub>4</sub>Cl<sup>†</sup> | 0.69 | 367 ± 3.7 | 79.6 ± 0.2 | 0.217 | ○ |
| 0.2% sorbitol + 10 mM NH<sub>4</sub>Cl | 0.55 | 360 ± 3.4 | 69.4 ± 2.3 | 0.193 | ○ |
| 0.2% galactose + 10 mM NH<sub>4</sub>Cl | 0.5 | 383 ± 5 | 70.4 ± 1.6 | 0.184 | ○ |
| 60 mM acetate + 10 mM NH<sub>4</sub>Cl<sup>†</sup> | 0.46 | 378 ± 7.8 | 65 ± 2.9 | 0.172 | ○ |
| 0.2% mannose + 10 mM NH<sub>4</sub>Cl | 0.41 | 390 ± 2.9 | 67.1 ± 1.6 | 0.172 | ○ |
| 0.1% mannose + 10 mM NH<sub>4</sub>Cl | 0.34 | 394 ± 6 | 59.9 ± 3.9 | 0.152 | ○ |
| 20 mM potassium aspartate<sup>†</sup> | 0.33 | 389 ± 2.6 | 59.1 ± 1.4 | 0.152 | ○ |
| 0.075% mannose + 10 mM NH<sub>4</sub>Cl | 0.29 | 398 ± 0.9 | 58.4 ± 0.9 | 0.147 | ○ |
| 0.2% glycerol + 10 mM arginine | 0.2 | 311 ± 5.6 | 40.43 ± 1.5 | 0.130 | ○ |
| 20 mM aspartate + 10 mM NH<sub>4</sub>Cl | 0.23 | 395 ± 3.6 | 52.9 ± 0.4 | 0.134 | ○ |
| 20 mM glutamate + 10 mM NH<sub>4</sub>Cl | 0.13 | 391 ± 7.7 | 46.1 ± 0.1 | 0.118 | ○ |
| 0.2% glycerol + 20 mM threonine | 0.035 | 287 ± 3.1 | 27.8 ± 0.3 | 0.097 | ○ |
| Stationary phase<sup>*</sup> | 0 | 384 ± 5.8 | 33 ± 0.4 | 0.086 | ○ |
| **Dai *et al.* 2016, + chloramphenicol** |  |  |  |  |  |
| RDM + 0.2% glucose + 10 mM NH<sub>4</sub>Cl + 2 µM Cm | 1.46 | 321 ± 4.4 | 159 ± 2.1 | 0.495 | ● |
| RDM + 0.2% glucose + 10 mM NH<sub>4</sub>Cl + 4 µM Cm | 1.08 | 294 ± 7.9 | 162 ± 5.6 | 0.551 | ● |
| RDM + 0.2% glucose + 10 mM NH<sub>4</sub>Cl + 6 µM Cm | 0.87 | 280 ± 4.6 | 163 ± 3.3 | 0.582 | ● |
| RDM + 0.2% glucose + 10 mM NH<sub>4</sub>Cl + 8 µM Cm | 0.57 | 272 ± 6.8 | 169 ± 2.9 | 0.621 | ● |
| 0.2% glucose + 10 mM NH<sub>4</sub>Cl + 2 µM Cm | 0.71 | 316 ± 7.7 | 113 ± 1.3 | 0.358 | ● |
| 0.2% glucose + 10 mM NH<sub>4</sub>Cl + 4 µM Cm | 0.53 | 291 ± 0.4 | 128 ± 3.2 | 0.440 | ● |
| 0.2% glucose + 10 mM NH<sub>4</sub>Cl + 6 µM Cm | 0.41 | 271 ± 3.4 | 132 ± 2.2 | 0.487 | ● |
| 0.2% glucose + 10 mM NH<sub>4</sub>Cl + 8 µM Cm | 0.33 | 270 ± 4.8 | 138 ± 3.4 | 0.511 | ● |
| 0.2% glucose + 10 mM NH<sub>4</sub>Cl + 9 µM Cm | 0.26 | 255 ± 0.5 | 145 ± 1.6 | 0.569 | ● |
| 0.2% fructose + 10 mM NH<sub>4</sub>Cl + 2 µM Cm | 0.46 | 348 ± 7.4 | 99.5 ± 2.1 | 0.286 | ● |
| 0.2% fructose + 10 mM NH<sub>4</sub>Cl + 4 µM Cm | 0.35 | 331 ± 8 | 107 ± 1.3 | 0.323 | ● |
| 0.2% fructose + 10 mM NH<sub>4</sub>Cl + 6 µM Cm | 0.27 | 319 ± 5.6 | 129 ± 3.2 | 0.394<sup>‡</sup> | ● |
| 0.2% fructose + 10 mM NH<sub>4</sub>Cl + 8 µM Cm | 0.21 | 302 ± 9.3 | 138 ± 4.9 | 0.457 | ● |
| 60 mM acetate + 10 mM NH<sub>4</sub>Cl + 3 µM Cm | 0.25 | 330 ± 3.7 | 81.2 ± 3.8 | 0.246 | ● |
| 60 mM acetate + 10 mM NH<sub>4</sub>Cl + 6 µM Cm | 0.18 | 308 ± 5 | 93.7 ± 0.9 | 0.304 | ● |
| 20 mM potassium aspartate + 2 µM Cm | 0.24 | 375 ± 6.6 | 86.8 ± 1 | 0.231 | ● |
| 20 mM potassium aspartate + 4 µM Cm | 0.17 | 360 ± 5.6 | 105 ± 2.8 | 0.292 | ● |
| **Basan *et al.* 2015, nutrient series** |  |  |  |  |  |
| MOPS + RDM + 0.2% glucose | 1.84 | 329 ± 13.9 | 153 ± 8.43 | 0.465 | □ |
| MOPS + 0.2% glucose + 0.2% casamino acids | 1.27 | 317 ± 16.3 | 115 ± 2.2 | 0.363 | □ |
| MOPS + 0.2% glucose<sup>†</sup> | 0.98 | 333 ± 11.5 | 97.9 ± 2.37 | 0.294 | □ |
| MOPS + 0.2% glycerol | 0.7 | 355 ± 16.8 | 83.4 ± 3.3 | 0.235 | □ |
| MOPS + 60 mM acetate | 0.45 | 378 ± 3.39 | 64.5 ± 5.9 | 0.171 | □ |
| MOPS + 0.2% mannose | 0.42 | 391 ± 8.32 | 66.1 ± 1.4 | 0.169 | □ |
| **Basan *et al.* 2015, + chloramphenicol** |  |  |  |  |  |
| MOPS + 0.2% glucose + 2 µM Cm | 0.75 | 339 ± 10.9 | 114 ± 2.66 | 0.336 | ■ |
| MOPS + 0.2% glucose + 4 µM Cm | 0.55 | 309 ± 5.89 | 127 ± 3.29 | 0.411 | ■ |
| MOPS + 0.2% glucose + 6 µM Cm | 0.42 | 300 ± 12.2 | 135 ± 6.15 | 0.450 | ■ |
| MOPS + 0.2% glucose + 8 µM Cm | 0.32 | 288 ± 6.68 | 143 ± 1.22 | 0.497 | ■ |

**FIG S1.**
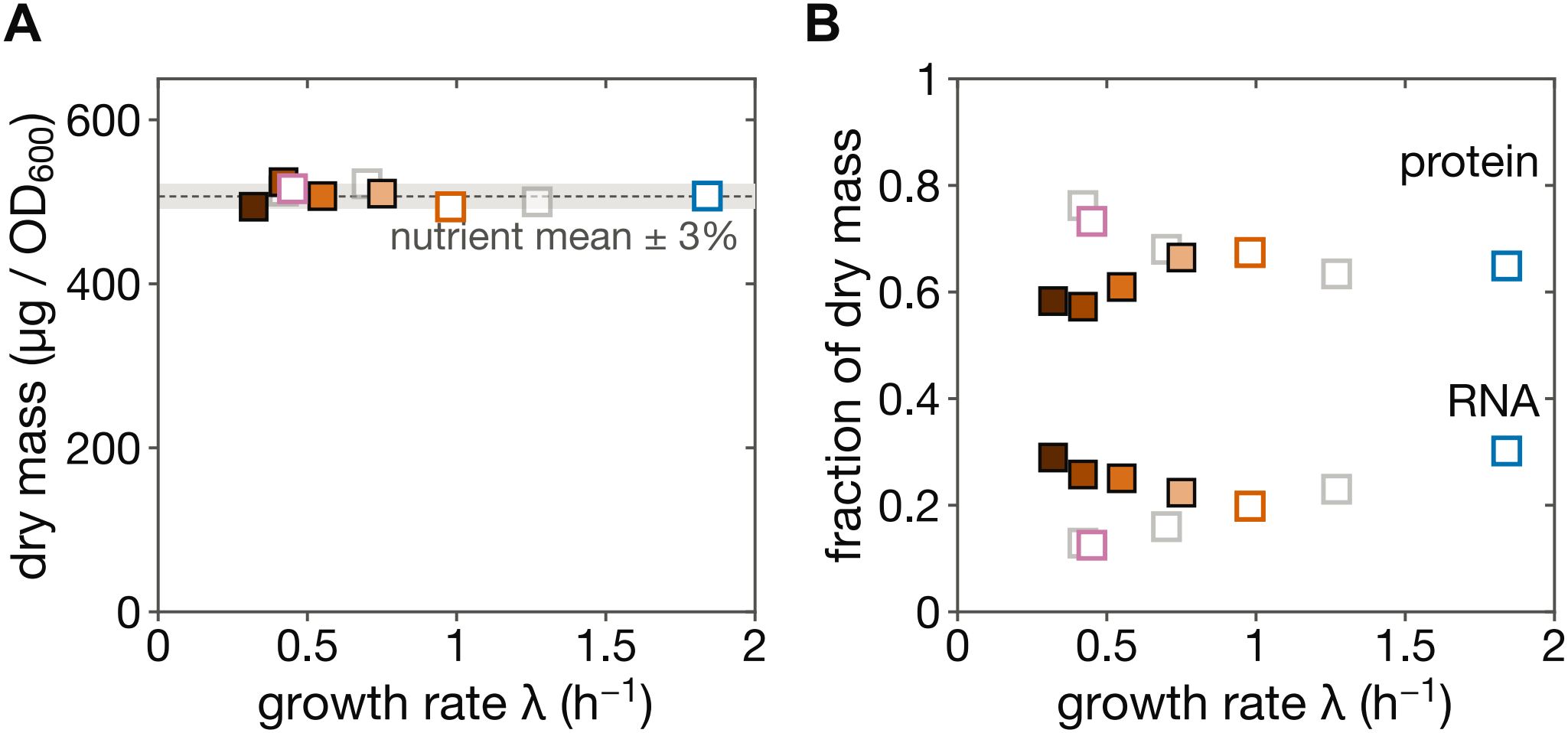
Dry mass per optical density remains approximately constant despite changes in biomass composition. Data from Basan *et al*. [7]; symbols as in Fig. 1: open squares, nutrient conditions without chloramphenicol (Cm); filled squares, glucose with 2, 4, 6 and 8 µM Cm (light to dark); colours as in Fig. 1. (**A**) Dry mass per OD_600_ as a function of growth rate *λ*. Dashed line: mean of the nutrient conditions (507 µg/OD_600_); grey band: ± 3%. All conditions, with and without Cm, lie within 494–524 µg/OD_600_. (**B**) Protein and RNA as fractions of the dry mass, computed from protein, RNA and dry mass per OD_600_. Along the nutrient series the protein fraction varies between 0.63 and 0.76 and the RNA fraction between 0.12 and 0.30; with Cm the protein fraction decreases to 0.57–0.66 and the RNA fraction increases to 0.22–0.29. Values are taken from Appendix Table S4 of Basan *et al*.; fractions are computed here. No error bars are shown, as the uncertainties are not reported.

